# Muscle-derived IGFBP3 couples skeletal muscle oxygen sensing to endothelial VEGFR2 signaling and capillarization

**DOI:** 10.64898/2026.12.25.776815

**Authors:** Junchul Shin, Soon-Gook Hong, Daniel G. Jovin, Barom Jeon, Soo Young Choi, Michelle L. Law, Joon-Young Park

**Affiliations:** Cardiovascular Research Center, Lewis Katz School of Medicine, Temple University, Philadelphia, Pennsylvania, U.S.A.; Department of Health, Human Performance, and Recreation, Robbins College of Health and Human Sciences, Baylor University, Waco, Texas, U.S.A.; Department of Human Sciences and Design, Robbins College of Health and Human Sciences, Baylor University, Waco, Texas, U.S.A.; Department of Kinesiology, Kyungpook National University, Sangju-si, South Korea; Department of Medicine, Division of Cardiology, UCLA, Los Angeles, California, U.S.A.; Cardiovascular Research Center, Section of Cardiovascular Medicine, Department of Internal Medicine, Yale University, New Haven, Connecticut, U.S.A.

**Keywords:** skeletal muscle, angiogenesis, PHD2, HIF-1α, IGFBP3, VEGFR2

## Abstract

Skeletal muscle vascularization by exercise training is one of the best ways to manage and treat peripheral artery disease. However, the molecular mechanisms by which skeletal muscle cells control endothelial cell angiogenesis are poorly understood. Here, we show that inducible skeletal muscle-specific prolyl hydroxylase domain 2 (PHD2) knockout (*iSkm-PHD2 KO*) mice have an enhanced response to exercise training, with greater maximal exercise capacity and capillary density after 6 weeks of treadmill exercise training than Phd2^f/f^ littermates. We examined the muscle secretome and found that paracrine factors released from skeletal muscle cells in which the hypoxic-response pathway has been activated by loss of PHD2 promote endothelial cell angiogenesis. Using RNA sequencing and a proteome array, we found that insulin-like growth factor-binding protein 3 (IGFBP3) is a pivotal mediator for promoting angiogenesis; knockdown of IGFBP3 abolished the pro-angiogenic activity of the secretome, and the secreted IGFBP3 was found to interact with vascular endothelial growth factor receptor 2 (VEGFR2). Pharmacological inhibition of VEGFR2 prevented the secretome from increasing endothelial cell migration and proliferation, suggesting that this response depends on VEGFR2 signaling. IGFBP3 was also elevated in skeletal muscle and plasma of *iSkm-PHD2 KO* mice. Our findings offer insight into a novel molecular mechanism in which the hypoxic-response pathway in skeletal muscle plays a critical role in enhancing skeletal muscle angiogenesis through a HIF-1α-IGFBP3-VEGFR2 axis.

**New & Noteworthy:** Inducible deletion of prolyl hydroxylase domain 2 (PHD2) in skeletal muscle increased maximal exercise capacity and capillary density after aerobic exercise training. Conditioned medium from PHD2-deficient myoblasts promoted endothelial migration, proliferation, and tube formation. RNA sequencing and a proteome array identified IGFBP3 as the responsible paracrine factor; its knockdown abolished the effect, and secreted IGFBP3 interacted with endothelial VEGFR2. These findings identify muscle-derived IGFBP3 as a signal coupling skeletal muscle oxygen sensing to capillary growth.

## Introduction

Approximately 8 to 12 million adults aged 40 years and older in the United States are affected by peripheral artery disease (PAD) (1, 2). Rarefaction of arterioles and capillaries in skeletal muscle represents a characteristic feature of advanced PAD (3–5). Current clinical guidelines recommend exercise therapy for patients with PAD (6), as it provides multiple benefits, including reduced pain, increased walking distance and exercise tolerance, and improved skeletal muscle revascularization (7–9).

Exercise is widely recognized as one of the most effective nonsurgical interventions for promoting skeletal muscle vascularization (10, 11). Exercise-induced angiogenesis is driven by several interacting stimuli, including increased blood flow and the resulting endothelial shear stress, mechanical stretch of contracting muscle, and metabolic signals (12–15). Nevertheless, the prevailing paradigm has largely emphasized the role of local hypoxia resulting from increased metabolic demand in contracting skeletal muscle, which activates hypoxia-inducible factor-1α (HIF-1α) and vascular endothelial growth factor (VEGF) signaling (11, 16–18). Accordingly, research in this area has primarily focused on the HIF-1α–VEGF axis as a major signaling pathway driving angiogenesis (14, 19, 20). Despite substantial research efforts, no pro-angiogenic therapy targeting this pathway has been established for the treatment of PAD. This therapeutic gap highlights the need to explore complementary or alternative molecular mechanisms underlying exercise-induced angiogenesis to identify novel therapeutic targets for PAD.

Prolyl hydroxylase domain 2 (PHD2) is a key oxygen-sensing enzyme that regulates HIF-1α stability (21). HIF-1α, a transcription factor, is involved in multiple physiological processes, including angiogenesis, metabolism, apoptosis, and erythropoiesis. Under normoxic conditions, HIF-1α is hydroxylated by prolyl hydroxylase domain proteins (PHD1, PHD2, and PHD3), with PHD2 serving as the predominant regulator of HIF-1α stability by facilitating its recognition and subsequent proteasomal degradation (22–26). In contrast, under hypoxic conditions, reduced PHD activity leads to HIF-1α stabilization and nuclear accumulation, where it activates the transcription of genes involved in hypoxic adaptation, including those regulating angiogenesis (27–29). Although the PHD2–HIF-1α pathway plays a central role in hypoxia-dependent angiogenic signaling, PHD2-dependent signaling in skeletal muscle that regulates angiogenesis through the release of paracrine factors warrants further investigation.

Emerging evidence suggests that skeletal muscle cells release extracellular factors capable of modulating endothelial angiogenesis under hypoxic conditions (30, 31). Consistent with this concept, conditioned medium (CM) collected from C2C12 myoblasts treated with hypoxia-induced mitogenic factor has been shown to promote tube formation in endothelial progenitor cells (32). These findings suggest that the muscle secretome may set angiogenic tone through paracrine communication with endothelial cells. However, the molecular mechanisms linking PHD2-dependent signaling in skeletal muscle to the regulation of endothelial angiogenic responses remain poorly understood.

Therefore, this study aimed to: (1) determine whether the skeletal muscle hypoxic-response pathway regulates muscle capillarization *in vivo*, using inducible skeletal muscle-specific PHD2 deletion, and *in vitro*, using PHD2 knockdown in myoblasts; (2) identify a paracrine mediator linking skeletal muscle cells to angiogenesis; and (3) investigate how paracrine factors released by muscle cells affect angiogenic functions in endothelial cells. Here, we show that factors secreted by PHD2-deficient skeletal muscle orchestrate endothelial angiogenesis, suggesting a novel molecular mechanism of intercellular communication between muscle and endothelial cells.

## Methods

### Study approval

All experiments were performed in accordance with the recommendations and the Guide for the Care and Use of Laboratory Animals of the National Institutes of Health. The protocol was approved by the Temple University Institutional Animal Care and Use Committee (Permit Number: 4798). All sacrifices were performed humanely under isoflurane anesthesia, and all efforts were made to minimize suffering.

### Animal experiments

To generate inducible skeletal muscle-specific PHD2 knockout (*iSkm-PHD2 KO*) mice, *Phd2* floxed mice (*Phd2^f/f^*) (Egln1 floxed, JAX:009672) were crossed with tamoxifen-inducible HSA-Cre-ERT2 mice (JAX:039097), in which Cre expression is driven by the human skeletal actin promoter. To delete floxed Phd2 at exon 2, we administered tamoxifen to 8–10-week-old male mice by intraperitoneal injection (75 mg/kg/day in corn oil) for 5 consecutive days. Age-matched *Phd ^f/f^* littermates received the same tamoxifen regimen and served as controls. After tamoxifen administration, the mice were randomly divided into two groups: sedentary (SED) and exercise-trained (EXTR). The exercise-trained group underwent 6 weeks of treadmill training. The mice were trained for 30 min per day at a speed of 15–18 m/min with a fixed slope of 5° for 5 days per week. After 6 weeks of aerobic treadmill exercise training, we performed a maximum exercise capacity test. For the maximum exercise test, running speed was set at 10 m/min for the first 15 min, increased to 12 m/min for 5 min, then increased to 15 m/min and maintained until exhaustion at a fixed slope of 5°. We defined exhaustion as the point at which a mouse would not continue to run for 15 s despite gentle brushing and low-voltage electrical stimulation. Because running capacity, body weight, and muscle mass differ substantially between sexes at this age, restricting the study to one sex reduced variance in the exercise-training outcomes and allowed the genotype × training interaction to be detected with the available group sizes. Thus, only male mice were studied. Whether the PHD2–IGFBP3 axis operates equivalently in female skeletal muscle was not determined.

### Cell culture

Single-donor human umbilical vein endothelial cells (HUVECs; Lonza, CC-2517) were cultured in EGM-2 BulletKit medium (Lonza, CC-3162), containing the supplied fetal bovine serum and growth factor SingleQuots, under standard conditions (37 °C in a humidified atmosphere containing 5% CO₂) as we described previously (33). C2C12 myoblasts (ATCC, CRL-1772) were cultured in high-glucose Dulbecco’s modified Eagle’s medium (DMEM) supplemented with 10% fetal bovine serum, 100 U/ml penicillin, and 100 µg/ml streptomycin as described previously (34), and were used between passages 6 and 12. For hypoxic exposure, C2C12 cells were placed in a humidified tri-gas incubator (Thermo Scientific, HERAcell 150i) maintained at 2% O₂, 5% CO₂, and balance N₂ at 37 °C for 24 h. Normoxic control cells received the same medium change at the same time and were maintained in parallel in a standard incubator (21% O₂, 5% CO₂) at 37 °C. The log-phase cells were transfected with 50 nM of either PHD2 or IGFBP3 small interfering RNA (siRNA) using Lipofectamine RNAiMAX (Invitrogen). To collect conditioned medium (CM), the growth medium was replaced 24 h after transfection; the replacement medium was then incubated with the cells under standard culture conditions for a further 24 h and was harvested. The harvested medium was centrifuged at 400 g for 5 min, and the supernatant was collected to exclude cell debris. Endothelial cells were treated with CM mixed with EGM-2 in a 1:1 ratio. To inhibit VEGFR2, VEGFR2 kinase inhibitor I (SU5408; CAS 15966-93-5), a cell-permeable indolin-2-one receptor tyrosine kinase (RTK) inhibitor selective for VEGFR2 (IC₅₀ = 70 nM), was dissolved in DMSO and added to CM at 0.5 µM. Control cells received an equivalent volume of DMSO. All endothelial cell experiments were carried out between passages 5 and 8.

### Immunoblotting

Cells were lysed in RIPA buffer (10 mM Tris-HCl, 5 mM EDTA, 150 mM NaCl, 1% Triton X-100, 0.1% SDS, 1% deoxycholate, pH 7.5) with phosphatase inhibitor and protease inhibitor, as described previously (35). Lysed cells were incubated on ice for 20 min and centrifuged at 13,500 g for 20 min at 4 °C. The protein concentration of the collected supernatants was quantified with the Pierce BCA protein assay kit (ThermoFisher, #23225). The lysate samples were separated on a Novex 4–20% Tris-glycine gel (ThermoFisher Scientific) and transferred to an Immobilon-P membrane (Millipore). The membrane was blocked with 3% BSA/TBST for 1 h at room temperature and incubated overnight with diluted primary antibodies at 4 °C. After primary antibody incubation, membranes were washed three times with TBST for 10 min and incubated with secondary antibody in 5% non-fat dry milk for 1 h at room temperature. The membrane was visualized by standard enhanced chemiluminescence (ThermoFisher Scientific). Antibodies were obtained from the following sources: β-actin (Sigma-Aldrich, A1978), α-tubulin (Sigma-Aldrich, T9026), GAPDH (Ambion/Thermo Fisher, AM4300), PHD2 (Cell Signaling, #4835), HIF-1α (Novus, NB100-479), VEGFR2 (Cell Signaling, #55B11), and IGFBP3 (ThermoFisher, PA5-14662).

### Immunohistochemistry

To determine muscle fiber type, soleus and tibialis anterior (TA) muscles were harvested from *Phd2*^f/f^ mice and *iSkm-PHD2 KO* mice and embedded in O.C.T. compound (Sakura, 4583) in liquid nitrogen-cooled methyl butane for cryosectioning. Skeletal muscle sections were washed with PBS and fixed with 4% PFA for 15 min. The sections were blocked with 0.3% Triton X-100/PBS and M.O.M. blocking reagent (Vector Laboratories) for 1 h at room temperature. Primary antibodies (slow myosin heavy chain; Sigma #M8421, myosin heavy chain 2A; Developmental Studies Hybridoma Bank, SC-71, and anti-laminin; Sigma, L9393) were incubated overnight at 4 °C. After primary antibody incubation, the samples were washed in PBS. The samples were then incubated with secondary antibodies in PBS for 1 h at room temperature, washed again in PBS, and mounted with mounting medium without DAPI (Vector Laboratories). Capillary density was evaluated by CD31 staining, and Pax7 staining was used to identify satellite cells. To quantify capillary density in muscle, frozen sections were blocked in PBS containing 0.3% Triton X-100 and 10% goat serum (Sigma) for 1 h at room temperature. Anti-mouse CD31 antibody (PECAM-1, BD Pharmingen) and a monoclonal mouse anti-Pax7 antibody (dilution 1:50) (Developmental Studies Hybridoma Bank, University of Iowa) were used as the primary antibody and was incubated overnight in blocking solution at 4°C. Alexa Fluor 488 goat anti-rat IgG in blocking solution was used as the secondary antibody for 1 h at room temperature. All slides were covered with Vectashield mounting medium (Vector Laboratories). All image detection was performed on a fluorescence microscope (C2+, Nikon), and images were analyzed using NIS-Elements software. The entire cross-section of the TA muscle was selected for CD31-positive counting and analyzed using ImageJ software. For microscopic imaging, sample slides were placed on the stage of an upright microscope and images were captured with a 20× objective lens (LD A-Plan 20×/0.3 Ph1, WD=4.2) using Axio Cam ICc1 and the Axio Vision image processing system. Cross-sectional area (CSA) assessment and densitometry analysis were performed using ImageJ (NIH).

### Wound healing assay

HUVECs were seeded in 24-well plates for the wound healing assay. The cell monolayer was scraped in a straight line to create a scratch using a p200 pipette tip. To remove cell debris, the wells were washed with warmed PBS, and the medium was then replaced. The plate was then placed in a 37 °C incubator for 6–24 h. Wound closure was quantified as the percentage reduction in the denuded area relative to the area at 0 h.

### Cell proliferation and viability assay

The 5-bromo-2′-deoxyuridine (BrdU) assay was performed to evaluate proliferating cells. For the assay, culture medium was removed and replaced with 10 µM BrdU labeling solution, and the cells were incubated at 37 °C for 2 h. The labeled cells were washed with PBS and then fixed with 3.7% PFA for 15 min. The fixed cells were permeabilized and blocked with 5% normal goat serum (NGS) in PBS. After blocking, the cells were incubated with a BrdU primary antibody (Novus, # NBP2-31161) in blocking buffer (5% NGS in PBS) overnight at room temperature. The next day, samples were washed with PBS and incubated with a fluorescently labeled secondary antibody (Alexa Fluor 488 goat anti-mouse, Invitrogen A11001) for 1 h at room temperature. After secondary antibody incubation, samples were mounted with a mounting solution containing DAPI. Cell proliferation was determined as the number of BrdU-positive cells divided by the total number of cells. For cell viability, HUVECs were cultured in a 96-well plate and were counted by DAPI staining after fixation with 2% PFA.

### Matrigel tube formation assay

The HUVEC tube formation assay was performed in a 24-well plate. Matrigel (Corning Matrigel Growth Factor Reduced, #356231) was thawed at 4 °C overnight the day before use. HUVECs were seeded in 24-well plates precoated with Matrigel. The plate was incubated at 37 °C, 5% CO_2_. Tube formation was observed at 4, 8, and 12 h using an inverted microscope. All images for tube formation were analyzed using ImageJ software, and the number of tubes and branch points was quantified.

### mRNA extraction and real-time quantitative PCR

Quantitative PCR was performed as we previously described (36). Briefly, cells were lysed in RNA lysis binding buffer (1 M Tris-HCl pH 7.5, 5 M LiCl, 0.5 M EDTA pH 8.0, 10% LiDS, 0.1 M DTT). mRNA was isolated using the Dynabeads mRNA DIRECT kit (ThermoFisher, #61011), and cDNA templates were obtained from poly-dT magnetic bead-captured mRNA by reverse transcription using SuperScript II (Invitrogen). mRNA expression levels were quantified by real-time PCR using SYBR Green fluorescence. Cycle threshold (Ct) values were normalized to the TIF gene. Primer sequences are listed in Supplementary Table 1.

### RNA-sequencing

PHD2 siRNA-transfected C2C12 myoblasts were lysed in RNA lysis binding buffer and stored at −80 °C until RNA was extracted. RNA was isolated using the RNeasy kit (Qiagen) following the manufacturer’s instructions. RNA quality and quantity were determined using a NanoDrop spectrophotometer (ThermoFisher). Total RNA (2 µg) was used for poly(A) selection to construct the RNA-seq library. The libraries were sequenced on an Illumina HiSeq platform (2 × 150 bp). Sequence reads were trimmed to remove possible adapter sequences and nucleotides with poor quality using Trimmomatic v.0.36. The trimmed reads were mapped to the *Mus musculus* GRCm38 reference genome available on ENSEMBL using the STAR aligner v.2.5.2b, which detects splice junctions and incorporates them to help align the entire read sequence. After extraction of gene hit counts, the gene hit count table was used for downstream differential expression analysis. Using DESeq2, gene expression was compared between the scramble siRNA- and PHD2 siRNA-transfected groups. The Wald test was used to generate *P*-values and log2 fold changes. Genes with an adjusted *P*-value < 0.05 and an absolute log2 fold change > 1 were identified as differentially expressed genes. Gene ontology analysis was performed on the statistically significant set of genes using GeneSCF v.1.1-p2. The MGI GO list was used to cluster the set of genes based on their biological processes and determine their statistical significance.

### Angiogenesis factor profiling

A proteome profiler mouse angiogenesis antibody array kit (R&D Systems, ARY015) was used according to the manufacturer’s protocol to detect angiogenesis-related proteins in CM collected from scramble siRNA- and PHD2 siRNA-transfected C2C12 myoblasts. The collected CM was centrifuged at 400 *g* for 5 min to remove cell debris. The array membrane was incubated with blocking buffer for 1 h at room temperature. After blocking, the samples and antibody mixtures were placed on the membrane and incubated overnight at 4 °C on a rocking shaker. The next day, the membrane was washed three times with 1× wash buffer. The membrane was then incubated with streptavidin-HRP buffer for 30 min at room temperature on a rocking shaker. Chemi Reagent Mix was applied to each membrane, and the membranes were imaged for quantification using an image analyzer (LAS-4000). Signals were quantified as relative pixel intensity.

### Mouse IGFBP3 ELISA

IGFBP3 concentration in CM from C2C12 myoblasts and in plasma was measured with a mouse IGFBP3 ELISA kit (ThermoFisher, #EMIGFBP3) according to the manufacturer’s protocol.

### Co-immunoprecipitation

The Dynabeads Co-Immunoprecipitation Kit (Life Technologies, Catalog #14321D) was used to perform co-immunoprecipitation, following the manufacturer’s protocol. For antibody coupling, 5 µg of antibody (VEGFR2 antibody, Cell Signaling #55B11) was used per mg of beads and incubated in a hybridization oven (37 °C) for 16–24 h. The next day, the antibody-coupled beads were washed and resuspended according to the manufacturer’s instructions. To extract protein, harvested HUVECs were resuspended in a 1:9 ratio of cell mass to extraction buffer (1× IP buffer; 100 mM NaCl; 2 mM MgCl₂; 1 mM DTT; protease inhibitor) on ice for 15 min. The cell lysate was centrifuged (2,600 g for 5 min) at 4 °C, and the supernatant was transferred to a fresh tube. Then, 1.5 mg of antibody-coupled beads were resuspended in the cell lysate at 4 °C for 45 min using a rotator. Samples were washed three times with extraction buffer and then with the kit’s final wash buffer containing 0.02% Tween-20. The protein complex was eluted in 60 μl elution buffer for 5 min at room temperature, and the eluate was recovered while the beads were held against the tube wall with a magnet. An aliquot of the cleared lysate was retained as the input fraction. We confirmed the protein interaction using immunoblotting as described above.

### Proximity ligation assay (PLA)

HUVECs were grown in an 8-well chamber and were fixed with 4% PFA for 15 min at room temperature. After washing with cold PBS, the cells were permeabilized with 0.1% Triton X-100 in PBS at room temperature for 10 min. After permeabilization, the cells were blocked in Duolink blocking solution for 60 min at 37 °C and then incubated with primary antibodies (VEGFR2 and IGFBP3) diluted in Duolink Antibody Diluent overnight at 4 °C. The subsequent steps (PLA probe incubation, ligation, and amplification) of the assay were carried out according to the manufacturer’s protocol (Sigma-Aldrich, #DUO92101) (37). After these steps, samples were washed with 1× wash buffer B at room temperature. All samples were mounted on slides using Duolink In Situ Mounting Medium with DAPI. Fluorescence images were acquired on a Zeiss Axio Observer inverted fluorescence microscope with a 63× oil-immersion objective. Identical exposure settings were applied to all conditions within an experiment. PLA signals were quantified from maximum-intensity projections of z-stacks: discrete PLA puncta and DAPI-stained nuclei were counted in each field using ImageJ (NIH), and the result was expressed as the number of PLA puncta per cell (Söderberg et al., 2006; Allalou and Wählby, 2009). A total of 200 cells from 10 randomly selected fields per condition were analyzed in each of three independent experiments by an investigator blinded to treatment (38, 39).

### Statistics

Data are presented as mean ± SEM. Comparisons between two groups were made using a two-tailed Student’s *t*-test. Comparisons across genotype groups were made using one-way analysis of variance (ANOVA) followed by Tukey’s post hoc test. For experiments with a 2 × 2 design (genotype × training status), a two-way ANOVA with Tukey’s post hoc test was used, and the genotype × training interaction is reported. Differences were considered significant at *P* < 0.05. Analyses were performed using GraphPad Prism 9.0.

## Results

### Skeletal muscle *Phd2* deletion enhances exercise adaptability and increases capillary formation

To determine the role of skeletal muscle PHD2 deletion in muscle vascularization *in vivo*, we used inducible skeletal muscle-specific knockout (*iSkm-Phd2 KO*) mice generated by crossing *Phd ^f/f^* with *HSA-Cre-ERT2*. We gave *iSkm-Phd2 KO* mice tamoxifen i.p. injections for 5 consecutive days to delete the skeletal muscle *Egln1* gene, which encodes the PHD2 protein. Five days after the last tamoxifen injection, PHD2 levels were measured by immunoblotting in the gastrocnemius m., soleus m., and liver to validate the tissue specificity of PHD2 deletion. PHD2 deletion reduced PHD2 levels in both the gastrocnemius and soleus muscles, whereas PHD2 levels were unchanged in the liver of *the iSkm-Phd2 KO* mice (Figure 1A).

**Figure 1.**
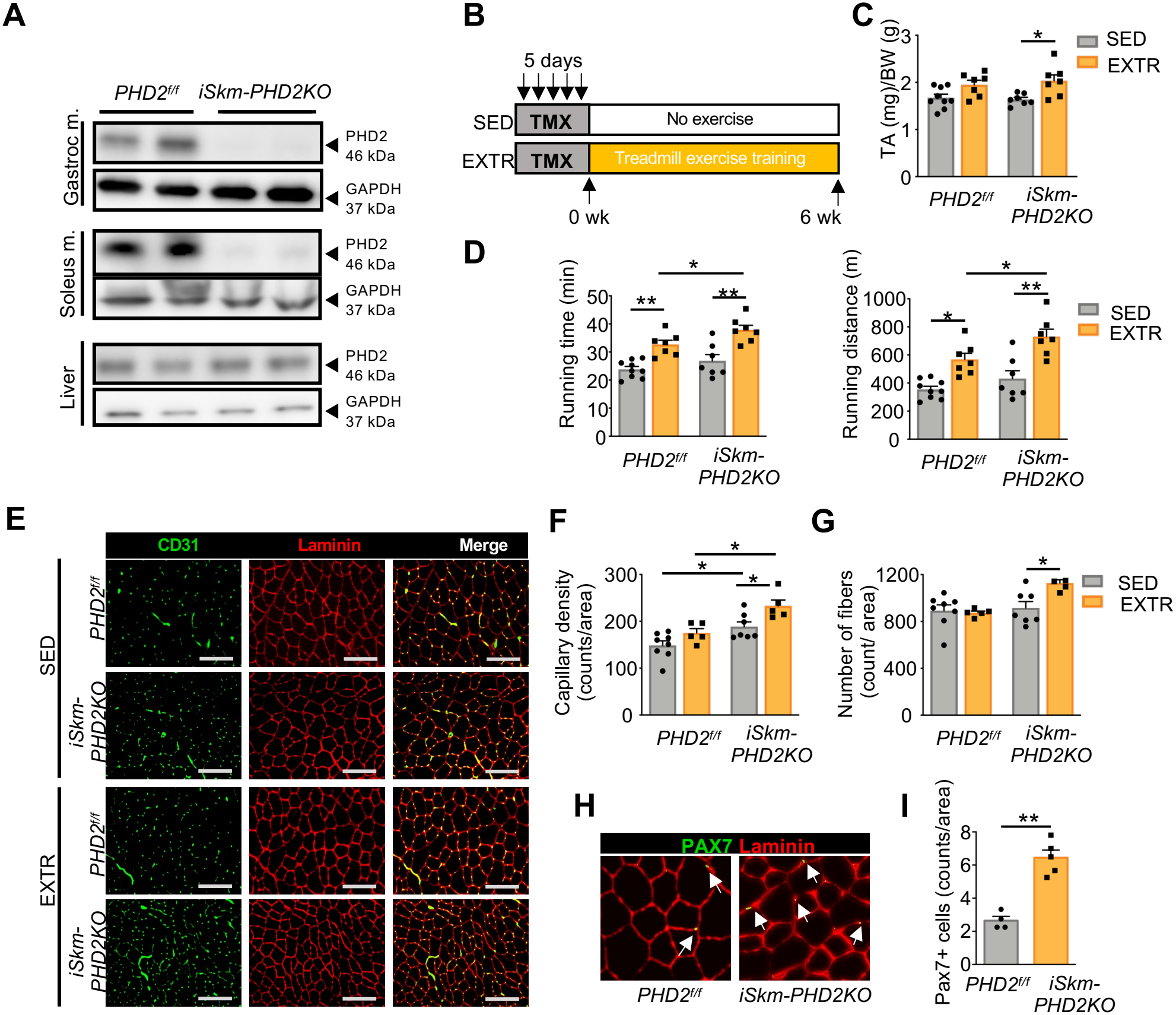
Skeletal muscle–specific PHD2 deletion increases capillarization and enhances treadmill performance after training. **(A)** Representative immunoblots of PHD2 in gastrocnemius muscle, soleus muscle, and liver from inducible skeletal muscle–specific PHD2 knockout (*iSkm-PHD2 KO*) mice and *Phd2^f/f^* littermates. GAPDH served as the loading control (n = 3 mice per group). **(B)** Mice received tamoxifen (TMX) for 5 days and then remained sedentary (SED) or underwent treadmill exercise training (EXTR) for 6 weeks. **(C)** Tibialis anterior (TA) muscle mass normalized to body mass (mg/g). **(D)** Running time (min) and distance (m) during a maximal treadmill exercise test. **(E)** Representative TA cross sections stained for CD31 (green) and laminin (red) in both genotypes under SED and EXTR conditions. **(F, G)** Numbers of CD31-positive capillaries (F) and muscle fibers (G) per field. **(H)** Representative TA sections from exercise-trained mice stained for Pax7 (green) and laminin (red). Arrowheads indicate Pax7-positive cells. **(I)** Number of Pax7-positive cells per field. Data are means ± SEM (n = 7–9 mice per group in C and D, 5–8 in F and G, and 4–5 in I). *P < 0.05 and **P < 0.01.

After tamoxifen administration, we performed 6 weeks of treadmill exercise training in *Phd2^f/f^* (control) and *iSkm-PHD2 KO* mice, and assessed the effect of exercise training in both genotypes before and after the training (Figure 1B). First, we evaluated the muscle/body weight ratio (*tibialis anterior m.*) and exercise capacity (maximum treadmill running distance and running time) (Figure 1C & 1D). *iSkm-PHD2 KO* mice had a significant increase in the muscle/body weight ratio after exercise training, whereas *Phd2^f/f^* mice did not (Figure 1C). Six weeks of exercise training significantly increased maximal exercise capacity in both *Phd2^f/f^* and *iSkm-PHD2 KO* mice; however, *iSkm-PHD2 KO* mice had greater post-training running distance and running time than *Phd2^f/f^* mice (Figure 1D).

To explore the role of PHD2 in skeletal muscle capillarization, capillary density was assessed by CD31 and laminin staining in the muscle (Figure 1E). Skeletal muscle-specific deletion of PHD2 increased muscle capillarization, as shown by significant increases in the number of CD31-positive capillaries per area compared with Phd2*^f/f^*. Exercise training further increased the number of capillaries in *iSkm-PHD2 KO* mice, but not significantly in Phd2*^f/f^* mice (Figure 1F). Because a shift toward more oxidative fibers would itself be expected to increase capillary density, we also examined muscle fiber-type composition in the muscle of sedentary and exercise-trained mice of both genotypes. Fiber-type distribution did not differ significantly between *Phd2^f/f^* and *iSkm-PHD2 KO* mice in either the sedentary or the exercise-trained condition (Supplementary Figure 1), indicating that the increase in capillarization was not simply a consequence of a shift toward more oxidative fibers.

Furthermore, exercise training increased the number of muscle fibers per cross-sectional area in exercise-trained *iSkm-PHD2 KO* mice compared with their sedentary counterparts (Figure 1G). To verify the effect of exercise training on myogenesis, we quantified the number of Pax7-positive cells in the muscle (Figure 1H). The number of Pax7-positive cells was significantly higher in exercise-trained *iSkm-PHD2 KO* mice than in exercise-trained *Phd2^f/f^* mice (Figure 1I). Because satellite cell activation accompanies fiber remodeling, and because newly formed fibers require a matched expansion of the capillary bed, this finding suggests that muscle PHD2 loss may coordinate myogenic and angiogenic remodeling during exercise training.

Taken together, these data indicate that PHD2 loss in skeletal muscle expands the skeletal muscle capillary bed and enhances the adaptive response to exercise training. Because PHD2 was deleted specifically in the muscle, the angiogenic signal must be transmitted from muscle cells to endothelial cells.

### The secretome from PHD2-deficient skeletal muscle cells promotes endothelial angiogenic responses

To investigate whether skeletal muscle PHD2 deficiency enhances endothelial angiogenic potential through muscle-derived secreted factors, we knocked down PHD2 in C2C12 myoblasts using small interfering RNA (siRNA) and collected CM 24 h after replacing the transfection medium (Figure 2A). Immunoblot analysis confirmed that PHD2 knockdown markedly reduced PHD2 protein expression while significantly increasing HIF-1α protein abundance compared with scrambled siRNA controls (Figure 2B). To determine whether PHD2 deficiency alters the angiogenic properties of the skeletal muscle secretome, HUVECs were treated with CM collected from PHD2-knockdown (siPHD2-CM) or control (scramble-CM) C2C12 myoblasts. We then assessed endothelial migration, proliferation, cell growth, and tube formation.

**Figure 2.**
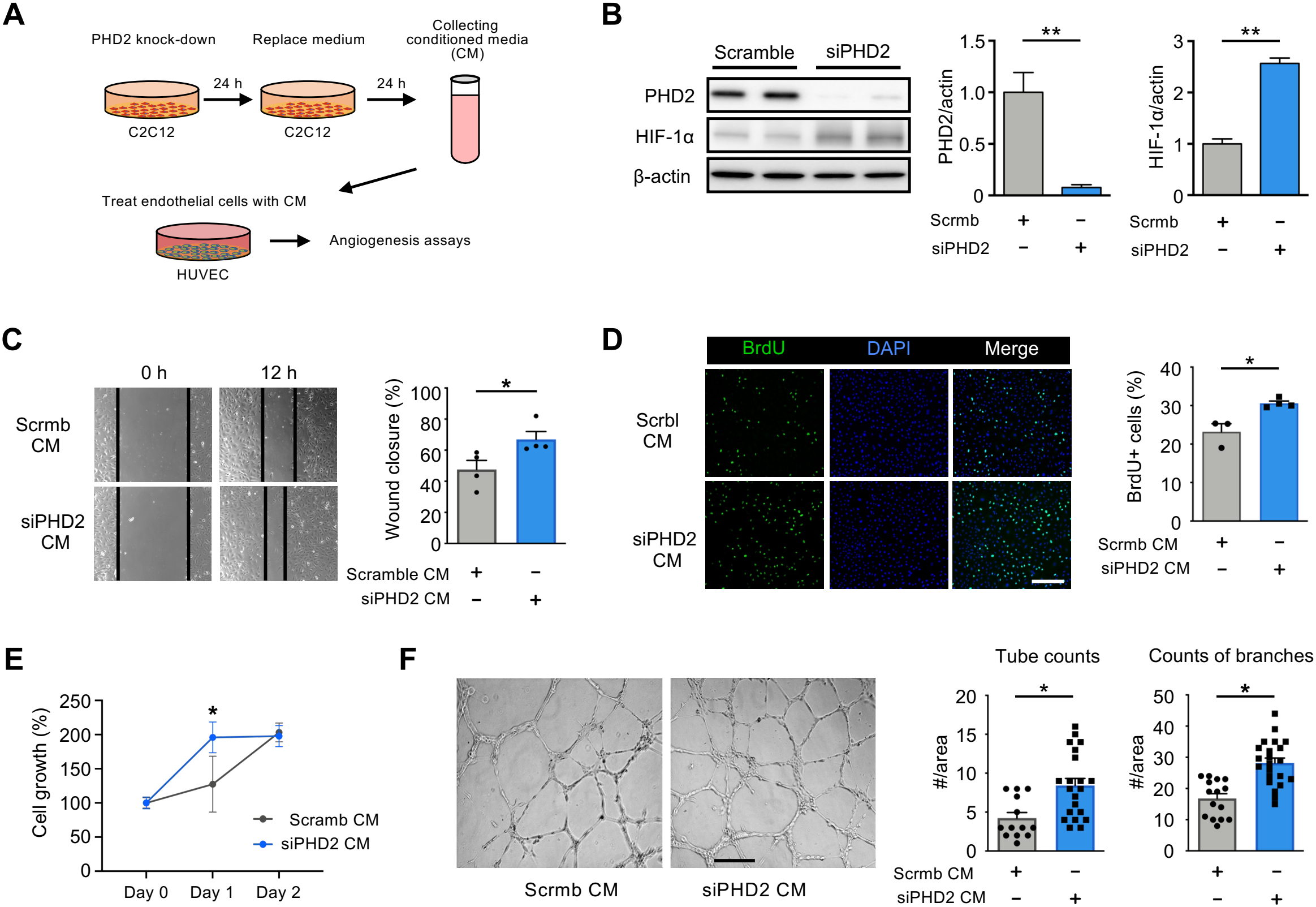
Conditioned medium from PHD2-deficient myoblasts promotes endothelial angiogenic responses. **(A)** C2C12 myoblasts were transfected with scrambled control or PHD2-targeting siRNA. The medium was replaced 24 h later. After an additional 24 h, conditioned medium (CM) was collected and applied to human umbilical vein endothelial cells (HUVECs) as scramble-CM or siPHD2-CM. **(B)** Representative immunoblots and densitometric quantification of PHD2 and HIF-1α in C2C12 myoblasts, normalized to β-actin (n = 3 per group). **(C)** Representative images at 0 and 12 h and percentage wound closure at 12 h. **(D)** Representative images of BrdU incorporation (green) and DAPI nuclear staining (blue) and percentage of BrdU-positive nuclei among all DAPI-stained nuclei. **(E)** HUVEC growth on days 0, 1, and 2, expressed as a percentage of the day 0 value. **(F)** Representative images of HUVEC networks on Matrigel and quantification of tubes and branch points. Data are means ± SEM (n = 4 per group in C–F). *P < 0.05 and **P < 0.01.

Treatment with siPHD2-CM significantly enhanced endothelial migration, as evidenced by increased wound closure compared with scramble-CM (Figure 2C). Consistently, BrdU incorporation was significantly increased in HUVECs treated with siPHD2-CM, indicating enhanced endothelial cell proliferation (Figure 2D). Cell growth analysis further demonstrated that siPHD2-CM increased endothelial cell growth (Figure 2E). Moreover, Matrigel tube formation assays revealed that siPHD2-CM significantly increased both the number of tubes and branch points compared with scramble-CM (Figure 2F). Collectively, these findings demonstrate that PHD2 deficiency in skeletal muscle cells modifies the secretome in a manner that promotes multiple endothelial angiogenic responses, including migration, proliferation, and capillary-like network formation.

To further investigate whether hypoxia-induced HIF-1α stabilization in skeletal muscle cells produces similar proangiogenic effects, C2C12 myoblasts were exposed to normoxia or hypoxia (2% O₂) for 24 h, followed by CM collection. Immunoblot analysis showed increased HIF-1α protein abundance under hypoxic conditions, along with elevated PHD2 protein expression (Supplementary Figure 2A). We next examined whether CM derived from hypoxia-exposed skeletal muscle cells enhances endothelial angiogenic responses. Compared with normoxic CM (CM-Nx), hypoxic CM (CM-Hx) significantly increased HUVEC migration, as demonstrated by greater wound closure (Supplementary Figure 2B). Similarly, BrdU incorporation was significantly elevated in HUVECs treated with CM-Hx, indicating enhanced endothelial proliferation (Supplementary Figure 2C). These findings demonstrate that both PHD2 knockdown and hypoxic exposure in skeletal muscle cells generate conditioned media with enhanced proangiogenic activity. The associated stabilization of HIF-1α under hypoxic conditions suggests that HIF-1α-associated changes in the skeletal muscle secretome may contribute to endothelial angiogenic responses. These results support a potential paracrine mechanism through which skeletal muscle cells regulate endothelial function and vascular remodeling.

### PHD2 deficiency enhances IGFBP3 expression and secretion from skeletal muscle cells

As we found that the PHD2-deficient skeletal muscle secretome promotes endothelial angiogenic responses, we next sought to identify potential muscle-derived factors responsible for these effects. To characterize transcriptional changes associated with PHD2 deficiency, RNA sequencing was performed in C2C12 myoblasts transfected with either scrambled control siRNA or PHD2-targeting siRNA. Transcriptomic analysis identified 1,012 upregulated and 795 downregulated genes following PHD2 knockdown. Gene ontology enrichment analysis revealed significant enrichment of biological processes associated with cell division, cell cycle regulation, sarcomere organization, muscle contraction, chromosome segregation, and glycolytic metabolism (Figure 3A). Hierarchical clustering of the top 30 differentially expressed genes demonstrated distinct transcriptional profiles between control and PHD2-deficient myoblasts, with *Igfbp3* among the differentially expressed genes (Figure 3B).

**Figure 3.**
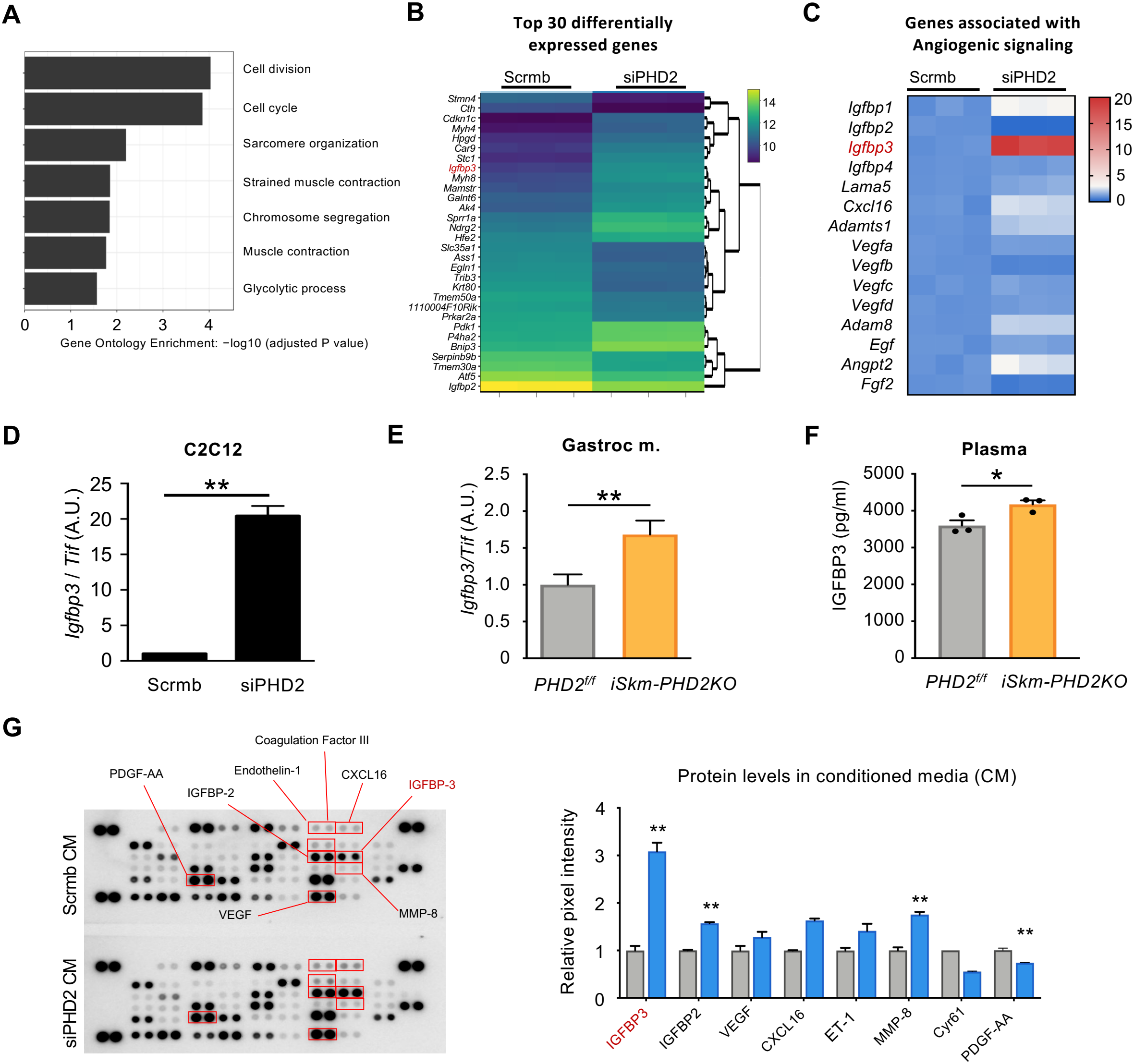
PHD2 deficiency increases IGFBP3 expression in skeletal muscle cells and IGFBP3 abundance in conditioned medium. **(A)** Gene Ontology biological processes enriched among differentially expressed genes in C2C12 myoblasts transfected with PHD2-targeting siRNA (siPHD2) versus scrambled control siRNA (scramble). Bars show −log₁₀ of the adjusted P value. **(B)** Heat map of log₂-transformed expression values for the 30 genes with the lowest adjusted P values. **(C)** Heat map of selected angiogenesis-related genes. Red labels identify Igfbp3 in both heat maps. RNA sequencing included three samples per group. **(D, E)** Relative Igfbp3 mRNA abundance in transfected C2C12 myoblasts (D) and gastrocnemius muscle from *Phd2 ^f/f^* and *iSKM-PHD2 KO* mice (E), measured by quantitative PCR and normalized to Tif. **(F)** Plasma IGFBP3 concentrations in the two genotypes. **(G)** Representative mouse angiogenesis antibody arrays and relative spot intensities for selected proteins in conditioned medium from control (gray) and PHD2-knockdown (blue) myoblasts. Red boxes identify selected antibody spots. Data are means ± SEM (n = 3 per group in D–F). *P < 0.05 and **P < 0.01.

To identify candidate factors potentially involved in skeletal muscle–endothelial communication, we further examined the expression profiles of genes associated with angiogenic signaling and secreted proteins. Among the selected angiogenesis-related genes, Igfbp3, which encodes insulin-like growth factor-binding protein 3 (IGFBP3), showed a marked increase after PHD2 knockdown (Figure 3C). Quantitative real-time PCR confirmed a marked increase in Igfbp3 mRNA expression in PHD2-deficient C2C12 myoblasts compared with scrambled siRNA controls (Figure 3D). To determine whether these findings extended to skeletal muscle *in vivo*, we assessed *Igfbp3* expression in the gastrocnemius muscle of inducible skeletal muscle-specific PHD2 knockout (*iSkm-PHD2 KO*) mice. Consistent with the *in vitro* findings, *Igfbp3* mRNA expression was significantly elevated in the gastrocnemius muscle of *iSkm-PHD2 KO* mice compared with *Phd ^f/f^* controls (Figure 3E). Furthermore, circulating IGFBP3 concentrations were significantly increased in *iSkm-PHD2 KO* mice, suggesting that skeletal muscle PHD2 deficiency is associated with increased systemic IGFBP3 availability (Figure 3F).

To determine whether PHD2 deficiency alters the secretion of angiogenesis-associated proteins, we analyzed conditioned medium (CM) collected from scrambled- and PHD2 siRNA-transfected C2C12 myoblasts using a proteome profiler angiogenesis array. Among the proteins examined, IGFBP3 exhibited the most pronounced increase in relative protein abundance following PHD2 knockdown (Figure 3G). IGFBP2 and matrix metalloproteinase-8 (MMP-8) also increased significantly, whereas platelet-derived growth factor-AA (PDGF-AA) decreased significantly. These findings indicate that PHD2 deficiency induces selective changes in the skeletal muscle secretome, with IGFBP3 emerging as a prominent candidate mediator of muscle-derived paracrine signaling.

Consistent with these findings, hypoxic exposure (2% O₂) increased IGFBP3 concentrations in C2C12-derived CM compared with normoxic conditions (Supplementary Figure 2D). Together with the increased HIF-1α protein abundance observed following PHD2 knockdown and hypoxic exposure (Figure 2B and Supplementary Figure 2A), these results suggest that IGFBP3 expression and secretion are associated with activation of hypoxia-responsive signaling pathways in skeletal muscle cells.

### Muscle-derived IGFBP3 contributes to the proangiogenic effects of the PHD2-deficient skeletal muscle secretome

We next investigated its functional contribution to endothelial angiogenic responses. To determine the role of muscle-derived IGFBP3, C2C12 myoblasts were transfected with IGFBP3-targeting siRNA alone or in combination with PHD2-targeting siRNA. Quantitative real-time PCR confirmed that IGFBP3 knockdown significantly reduced *Igfbp3* mRNA expression by approximately 75% compared with scrambled siRNA controls (Figure 4A). Consistent with our previous findings, IGFBP3 concentrations were markedly elevated in conditioned medium (CM) collected from PHD2-deficient C2C12 myoblasts, whereas simultaneous knockdown of PHD2 and IGFBP3 substantially attenuated this increase (Figure 4B).

**Figure 4.**
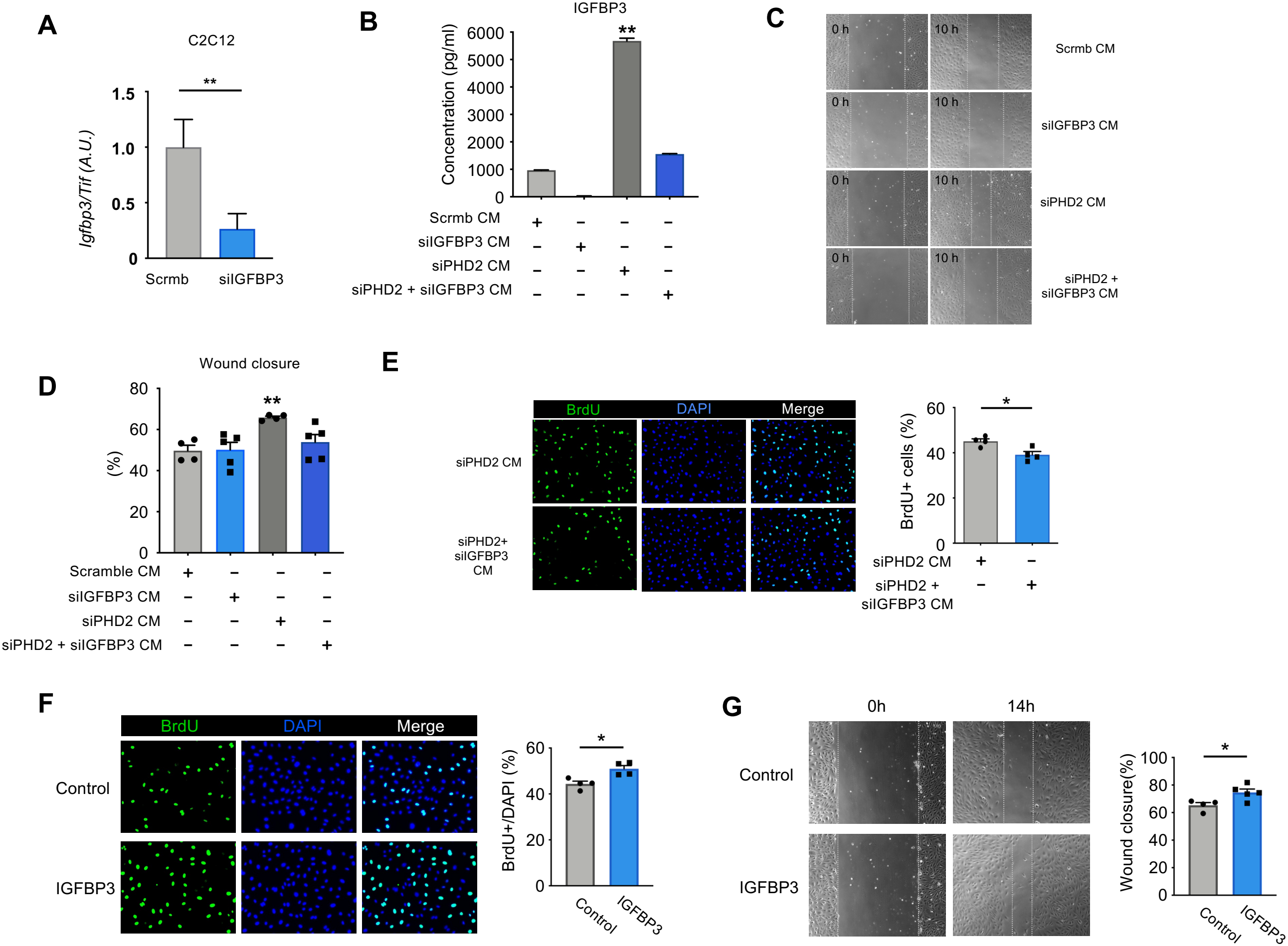
Muscle-derived IGFBP3 contributes to endothelial proliferation and wound closure. **(A)** Relative Igfbp3 mRNA abundance in C2C12 myoblasts transfected with scrambled or IGFBP3-targeting siRNA, normalized to Tif. **(B)** IGFBP3 concentrations measured by ELISA in conditioned medium (CM) from myoblasts transfected with scrambled siRNA, siIGFBP3, siPHD2, or both siPHD2 and siIGFBP3. **(C, D)** Representative images of HUVEC monolayers at 0 and 10 h (C) and percentage wound closure at 10 h (D) after exposure to the four CM preparations. **(E)** BrdU incorporation in HUVECs treated with CM from myoblasts subjected to PHD2 knockdown alone or combined PHD2 and IGFBP3 knockdown. **(F, G)** HUVECs received recombinant human IGFBP3 or control treatment. Representative images and quantification of BrdU incorporation (F) and wound closure at 14 h (G). In E and F, BrdU-positive nuclei (green) are expressed as a percentage of DAPI-stained nuclei (blue). Data are means ± SEM (n = 3 per group in A and B, 5 in D, 4 in E and F, and 4–5 in G). *P < 0.05 and **P < 0.01.

To determine whether muscle-derived IGFBP3 contributes to the enhanced endothelial angiogenic responses induced by PHD2 deficiency, HUVECs were treated with CM collected from scrambled control, IGFBP3-knockdown, PHD2-knockdown, or combined PHD2/IGFBP3-knockdown C2C12 myoblasts. Wound-healing assays demonstrated that siPHD2-CM significantly increased endothelial migration compared with scramble-CM (Figures 4C and 4D).

This enhancement was attenuated following treatment with combined siPHD2 + siIGFBP3-CM, with wound closure returning toward control levels. Similarly, BrdU incorporation was significantly reduced in HUVECs treated with combined siPHD2 + siIGFBP3-CM compared with siPHD2-CM (Figure 4E). These findings suggest that IGFBP3 contributes to the enhanced endothelial migration and proliferation induced by the PHD2-deficient skeletal muscle secretome. To further investigate whether IGFBP3 alone is sufficient to promote endothelial angiogenic responses, HUVECs were treated with recombinant human IGFBP3. Exogenous IGFBP3 treatment significantly increased BrdU incorporation compared with untreated controls, indicating enhanced endothelial proliferation (Figure 4F). Consistently, recombinant IGFBP3 significantly increased endothelial migration, as demonstrated by greater wound closure (Figure 4G). These findings indicate that IGFBP3 can independently promote endothelial proliferation and migration, recapitulating key proangiogenic effects observed following treatment with the PHD2-deficient muscle secretome.

Collectively, these loss-of-function and gain-of-function experiments identify muscle-derived IGFBP3 as an important contributor to the proangiogenic activity of the PHD2-deficient skeletal muscle secretome. The attenuation of endothelial angiogenic responses following IGFBP3 knockdown, together with their enhancement by recombinant IGFBP3, supports a functional role for IGFBP3 in skeletal muscle–endothelial paracrine communication.

### Muscle-derived IGFBP3 associates with VEGFR2 to promote endothelial angiogenic responses

Having established that muscle-derived IGFBP3 contributes to the proangiogenic activity of the PHD2-deficient skeletal muscle secretome, we next investigated the potential signaling mechanisms underlying its effects on endothelial cells. We focused on VEGFR2, a key regulator of endothelial angiogenic signaling, based on previous evidence that recombinant human IGFBP3 increases VEGFR2 and VEGFR1 expression in endothelial progenitor cells (31). To examine the potential association between IGFBP3 and VEGFR2, we performed co-immunoprecipitation (co-IP) assays in HUVECs treated with CM derived from scrambled control or PHD2-knockdown C2C12 myoblasts. Immunoblot analysis revealed increased IGFBP3 co-immunoprecipitation with VEGFR2 in HUVECs treated with siPHD2-CM compared with scramble-CM, suggesting enhanced association between these proteins (Figure 5A).

**Figure 5.**
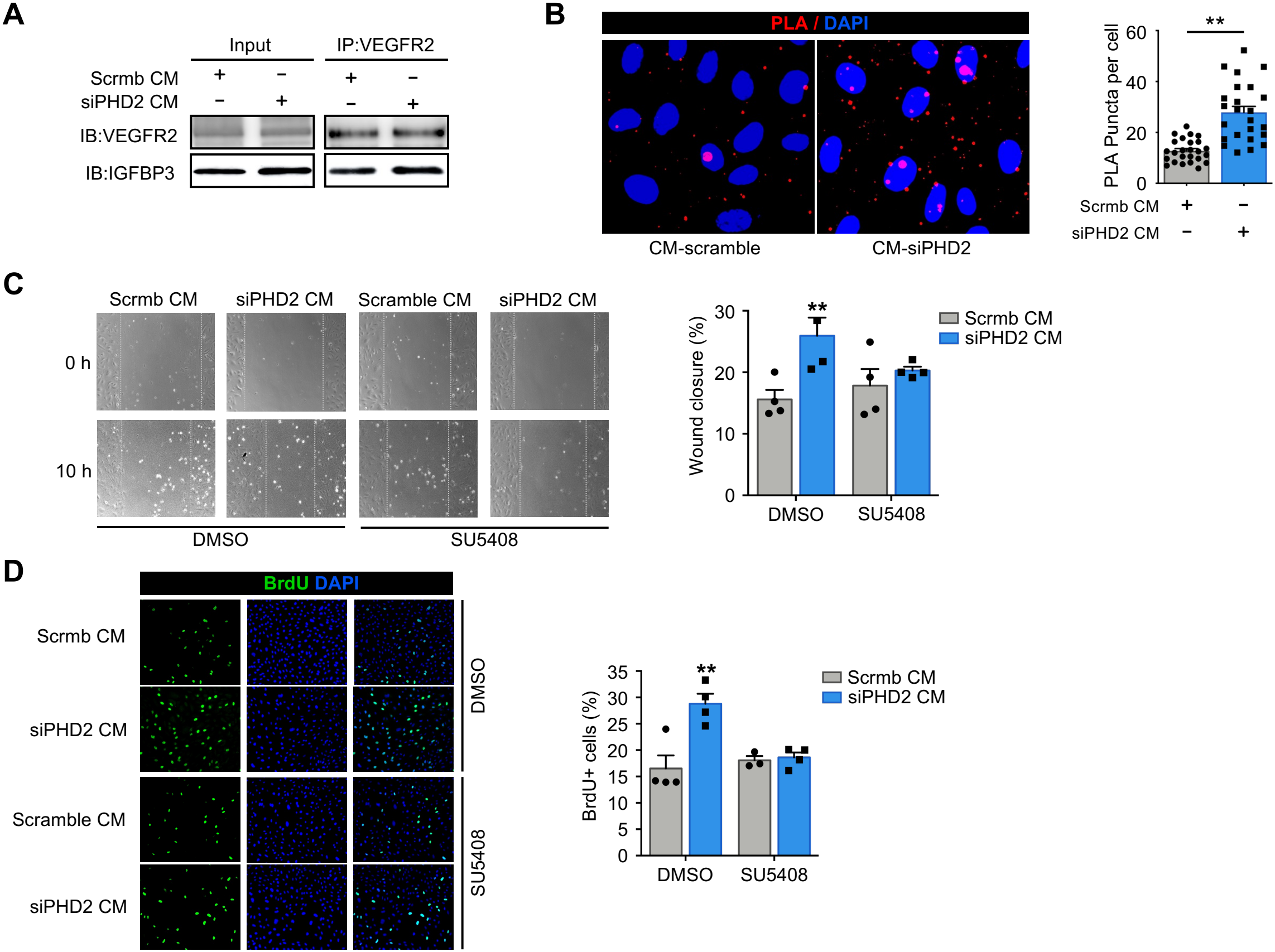
IGFBP3–VEGFR2 association and the effects of SU5408 on endothelial responses to conditioned medium. Human umbilical vein endothelial cells (HUVECs) were exposed to conditioned medium from C2C12 myoblasts transfected with scrambled siRNA (scramble-CM) or PHD2-targeting siRNA (siPHD2-CM). **(A)** Representative immunoblots of VEGFR2 and IGFBP3 in input lysates and VEGFR2 immunoprecipitates. **(B)** Representative proximity ligation assay (PLA) images and quantification of PLA puncta per cell. Red puncta indicate proximity between IGFBP3 and VEGFR2. DAPI labels nuclei (blue). **(C, D)** HUVECs received scramble-CM or siPHD2-CM in the presence of vehicle (DMSO) or SU5408 (0.5 µM). (C) Representative images at 0 and 10 h and percentage wound closure at 10 h. (D) Representative images of BrdU incorporation (green) and DAPI staining (blue) and percentage of BrdU-positive nuclei among all DAPI-stained nuclei. Data are means ± SEM (n = 4 per group in C and D). **P < 0.01.

To further examine the spatial proximity of IGFBP3 and VEGFR2 in endothelial cells, we performed an *in situ* proximity ligation assay (PLA) (Figure 5B). HUVECs treated with siPHD2-CM exhibited a significantly greater number of PLA-positive puncta per cell compared with scramble-CM-treated cells. These findings support increased proximity and association between IGFBP3 and VEGFR2 in endothelial cells exposed to the PHD2-deficient skeletal muscle secretome.

We next investigated whether VEGFR2-associated signaling contributes to the enhanced endothelial angiogenic responses induced by siPHD2-CM. HUVECs were treated with scramble-CM or siPHD2-CM in the presence or absence of SU5408 (0.5 µM), a potent and selective inhibitor of VEGFR2 kinase activity. Under vehicle-treated conditions, siPHD2-CM significantly enhanced endothelial migration, as demonstrated by increased wound closure compared with scramble-CM (Figure 5C). However, SU5408 treatment attenuated this response, eliminating the significant difference in wound closure between the two CM groups. Similarly, siPHD2-CM significantly increased endothelial proliferation, as assessed by BrdU incorporation, under vehicle-treated conditions, whereas this enhancement was no longer observed following SU5408 treatment (Figure 5D).

These findings demonstrate that the PHD2-deficient skeletal muscle secretome enhances the association and spatial proximity of IGFBP3 with VEGFR2 in endothelial cells. Furthermore, pharmacological inhibition of VEGFR2-associated signaling attenuates the enhanced endothelial migration and proliferation induced by siPHD2-CM, suggesting that VEGFR2-associated signaling contributes to the proangiogenic effects of the PHD2-deficient skeletal muscle secretome.

## Discussion

Hypoxic conditions have been identified as a crucial stimulus for skeletal muscle vascularization; however, the molecular mechanisms of skeletal muscle-mediated angiogenesis remain unclear. In this study, we revealed a novel signaling pathway originating from PHD2-deficient muscle cells that affects the endothelial cell angiogenic program. Here we reported that *1)* skeletal muscle-specific PHD2 deletion in mice significantly increased capillary formation in skeletal muscle as well as the exercise training effect; *2)* the hypoxic-response pathway in skeletal muscle cells dramatically increased the release of IGFBP3 protein, which regulates endothelial cell angiogenesis; and *3)* the IGFBP3 derived from muscle cells interacts with endothelial cell VEGFR2 to promote angiogenesis. These findings provide the first evidence that skeletal muscle IGFBP3 is a key part of the PHD2-signaling pathway modulating endothelial cell angiogenesis.

HIF-1α is an essential transcription factor regulating many genes associated with angiogenesis (28, 29, 40), and it plays an especially important role in regulating angiogenic signals under hypoxic conditions (22, 41, 42). Importantly, the classical HIF-1α–VEGF axis has been studied predominantly as a program acting within the endothelium itself, whereas the pathway described here is multicellular: the oxygen sensor is disabled in the myofiber, and the angiogenic signal is delivered to a neighboring cell type. This distinction may explain why targeting HIF-1α or VEGF within the endothelium alone has proven insufficient, since hypoxia and loss of PHD2 in endothelial cells have been reported to reduce, rather than enhance, endothelial proliferation, tube formation, and nitric oxide (NO) production, and to increase endothelial inflammation (43, 44). Perhaps the impaired mitochondrial function under the hypoxic-response pathway may be implicated in the reduction of angiogenic potential in that setting, since mitochondrial respiratory function is necessary for endothelial cell angiogenesis (45, 46).

Previous studies reported that skeletal muscle-specific VEGF deficiency impaired capillary formation (47), and that endothelial cell angiogenic function is regulated by skeletal muscle-derived exosomes (31). This evidence implies that pro-angiogenic signaling may be stimulated by muscle-derived paracrine factors. Thus, we focused on the paracrine signaling promoted by the hypoxic response in muscle that may underlie the angiogenesis process. We first found that the paracrine factors released from skeletal muscle cells exposed to hypoxia or deficient in PHD2, a crucial oxygen sensor and main regulator of the HIF-1α subunit (22, 48), improved endothelial cell angiogenic potential by enhancing proliferation, cell growth, migration, and tube formation.

Also, RNA-sequencing data suggests that loss of PHD2 in myoblasts leads to increased glycolytic metabolism and cell proliferation, as well as increased expression of genes related to angiogenesis. Among those pro-angiogenic factors, IGFBP3, which regulates IGF availability, endothelial proliferation, tube formation, and apoptosis (49–52), was dramatically elevated in PHD2-deficient muscle. Furthermore, the hypoxic-response pathway in muscle cells significantly increased IGFBP3 release into the extracellular space.

We tested the role of IGFBP3 in angiogenesis by blocking IGFBP3 in PHD2-deficient muscle cells. CM from muscle cells deficient in both IGFBP3 and PHD2 failed to accelerate endothelial cell angiogenesis. Moreover, endothelial cells treated with human recombinant IGFBP3 showed increased migration and proliferation. Earlier studies have shown that IGFBP3 directly regulates VEGF receptors 1 and 2 and promotes endothelial cell proliferation and tube formation (49, 52). Along with our results, this suggests that IGFBP3 is a sufficient mediator in skeletal muscle-to-endothelial cell communication to promote angiogenesis.

To address this mechanism, we assessed the interaction between IGFBP3 and VEGFR2, which is a principal pro-angiogenic receptor driving downstream angiogenic signaling pathways in endothelial cells(53–56). Interestingly, we found that muscle-derived IGFBP3 interacts with VEGFR2 and may thereby activate pro-angiogenic signaling in endothelial cells. Also, we observed that inhibition of VEGFR2 by the VEGFR2 tyrosine kinase inhibitor SU5408 in endothelial cells cultured with siPHD2-CM failed to increase angiogenic potential. This indicates that VEGFR2 is required for IGFBP3 secreted from muscle cells to promote endothelial cell angiogenesis.

Our findings identify VEGFR2 as a functional mediator of the proangiogenic effects of muscle-derived IGFBP2. Although co-immunoprecipitation and proximity ligation assays support a molecular association between IGFBP3 and VEGFR2 whether this association reflects direct receptor binding or the formation of a multiprotein signaling complex remains to be determined. Previous biochemical studies, demonstrating a lack of detectable binding between IGFBP3 and VEGF-A165 (57), raise the intriguing possibility that IGFBP3 modulates VEGF signaling through a noncanonical mechanism. However, the specific molecular mechanism underlying IGFBP3–VEGFR2 binding specificity warrants future studies.

*iSkm-PHD2 KO* mice showed an increase in capillary density independent of exercise training, as well as an enhancement of the training effect on capillary formation, exercise capacity, and the activation of satellite cells after 6 weeks of treadmill exercise training compared with *Phd2^f/f^* mice. Moreover, IGFBP3 levels were elevated in both skeletal muscle tissue and plasma of *iSkm-PHD2 KO* mice. These data are aligned with our *in vitro* experimental results and are consistent with previously published data showing that *Rosa26*-PHD2KO mice had increased skeletal muscle capillary density and maximal exercise capacity after treadmill exercise training (58, 59).

In the past decade, skeletal muscle VEGF has been thought of as a key mediator for pro-angiogenic signaling (18, 47). However, we discovered muscle-derived IGFBP3 as a novel paracrine factor accelerating angiogenic signaling downstream of the skeletal muscle PHD2-dependent pathway, via an interaction with VEGFR2. Taken together, our findings suggest that skeletal muscle IGFBP3 may be a potential new therapeutic target for promoting angiogenesis in patients with PAD.

Together, these findings support a model in which skeletal muscle-specific PHD2 deficiency promotes endothelial angiogenic responses by altering muscle-derived paracrine signaling (Figure 6). Loss of PHD2 increases HIF-1α protein abundance and enhances IGFBP3 expression and secretion from skeletal muscle cells. Secreted IGFBP3 contributes to endothelial migration and proliferation, potentially through its association with VEGFR2 and VEGFR2-associated signaling. These findings identify a previously underexplored skeletal muscle–endothelial communication pathway through which PHD2 deficiency enhances endothelial angiogenic potential and may contribute to increased skeletal muscle capillarization (Figure 6).

**Figure 6.**
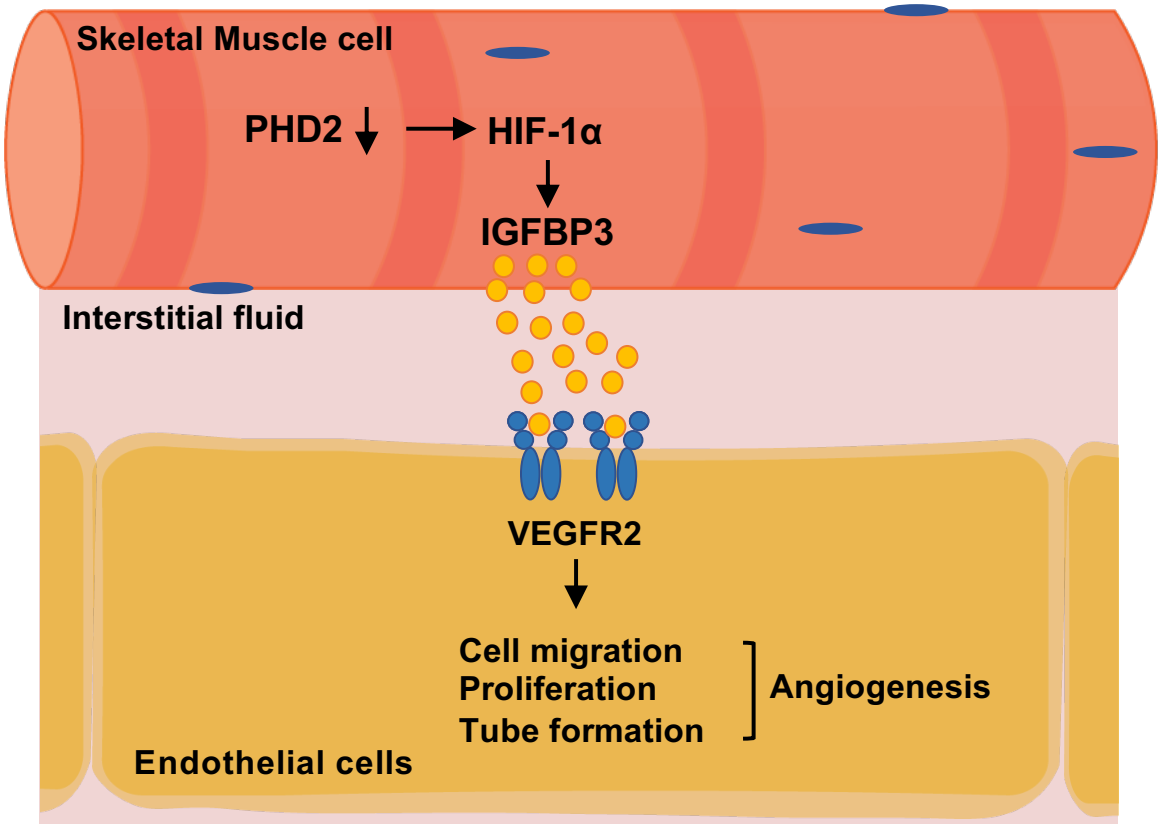
Proposed role of muscle-derived IGFBP3 in skeletal muscle–endothelial signaling. PHD2 deficiency in skeletal muscle cells increases HIF-1α abundance and IGFBP3 secretion. The model proposes that IGFBP3 released into the interstitial fluid associates with endothelial VEGFR2 and promotes endothelial migration and proliferation. Conditioned medium from PHD2-deficient myoblasts also enhances capillary-like tube formation. These responses may contribute to increased skeletal muscle capillarization. The arrows depicting HIF-1α regulation of IGFBP3 and IGFBP3-mediated activation of VEGFR2 represent proposed mechanisms. The specific contribution of IGFBP3 to tube formation remains to be established.

## Limitations

Several limitations should be acknowledged. First, the *in vitro* mechanism was established in C2C12 myoblasts and HUVECs, and the muscle-to-endothelium signal was not tested in primary myotubes or in muscle microvascular endothelial cells. Second, although IGFBP3 knockdown abolished the pro-angiogenic activity of the PHD2-deficient secretome, we did not test whether neutralizing IGFBP3 *in vivo* prevents the capillary expansion seen in *iSkm-PHD2 KO* mice. Third, the basis of IGFBP3–VEGFR2 binding specificity, and whether the interaction is direct or bridged by an additional partner, remains undetermined. Fourth, as noted above, the relationship between endothelial mitochondrial biogenesis and the IGFBP3–VEGFR2 axis was not resolved.

## Grants

This work was supported by funding from the National Institutes of Health (R01HL126952). Dr. Shin was supported by an Award from the American Heart Association and the Beatrice F. Nicoletti Post-Doctoral Research Fellowship (19POST34450157).

## Author Contributions

JCS and JYP conceived and designed research; JCS, SGH, DGJ, SYC, and BMM performed experiments; JCS analyzed data; JCS, SGH, MLL, and JYP interpreted results of experiments; JCS and SGH prepared figures; JCS drafted manuscript; JYP, BJ, and MLL edited and revised manuscript; All authors approved final version of manuscript.

## Acknowledgments

We thank all other lab members who provided insightful comments and support for this work.

## Data availability

All data supporting the results of this study are available from the corresponding author upon reasonable request.

## Abbreviations

BrdU: 5-bromo-2′-deoxyuridine
CM: conditioned medium
CSA: cross-sectional area
EC: endothelial cell
EXTR: exercise-trained
HIF-1α: hypoxia-inducible factor-1α
HUVEC: human umbilical vein endothelial cells
IGFBP3: insulin-like growth factor-binding protein 3
PAD: peripheral artery disease
PHD2: prolyl hydroxylase domain 2
PLA: proximity ligation assay
SED: sedentary
SKM: skeletal muscle
TA: tibialis anterior
VEGF: vascular endothelial growth factor
VEGFR2: vascular endothelial growth factor receptor 2

## FIGURE LEGENDS

Supplementary Figure 1. Skeletal muscle fiber-type distribution by genotype and training status

**(A)** Representative transverse muscle sections from *Phd2^f/f^* and *iSkm-PHD2 KO* mice under sedentary (SED) and exercise-trained (EX) conditions. **(B)** Stacked bars show the percentages of type I (yellow), type IIa (orange), and type IIb (red) fibers in each group.

Supplementary Figure 2. Hypoxia increases IGFBP3 concentrations in myoblast-conditioned medium and enhances endothelial responses to the medium

**(A)** Representative immunoblots of HIF-1α and PHD2 in C2C12 myoblasts exposed to normoxia or hypoxia (2% O₂) for 24 h. β-Actin served as the loading control. **(B, C)** HUVECs were treated with conditioned medium from normoxic (CM-Nx) or hypoxic (CM-Hx) myoblasts. (B) Representative images at 0 and 14 h and percentage wound closure at 14 h. (C) Representative images of BrdU incorporation (green) and DAPI staining (blue) and percentage of BrdU-positive nuclei among all DAPI-stained nuclei. **(D)** IGFBP3 concentrations in CM-Nx and CM-Hx measured by ELISA. Data are means ± SEM (n = 3 per group in A and D, 5 in B, and 4 in C). *P < 0.05 and **P < 0.01.

