## Supplementary figures and images for "Muscle-derived IGFBP3 couples skeletal muscle oxygen sensing to endothelial VEGFR2 signaling and capillarization"

### Supplemental Figures

#### Supplementary figure 1

**A**

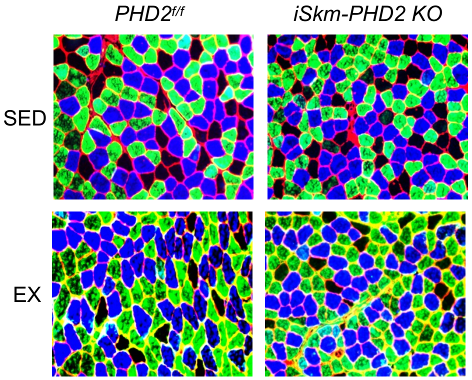


**B**

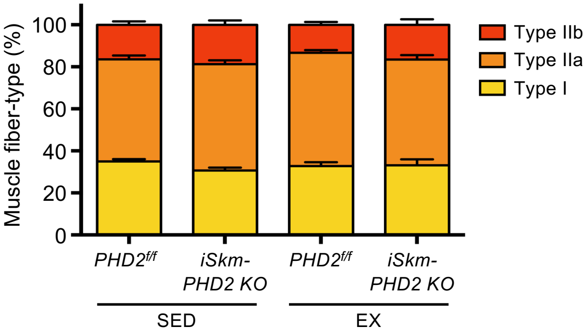

#### Supplementary figure 2

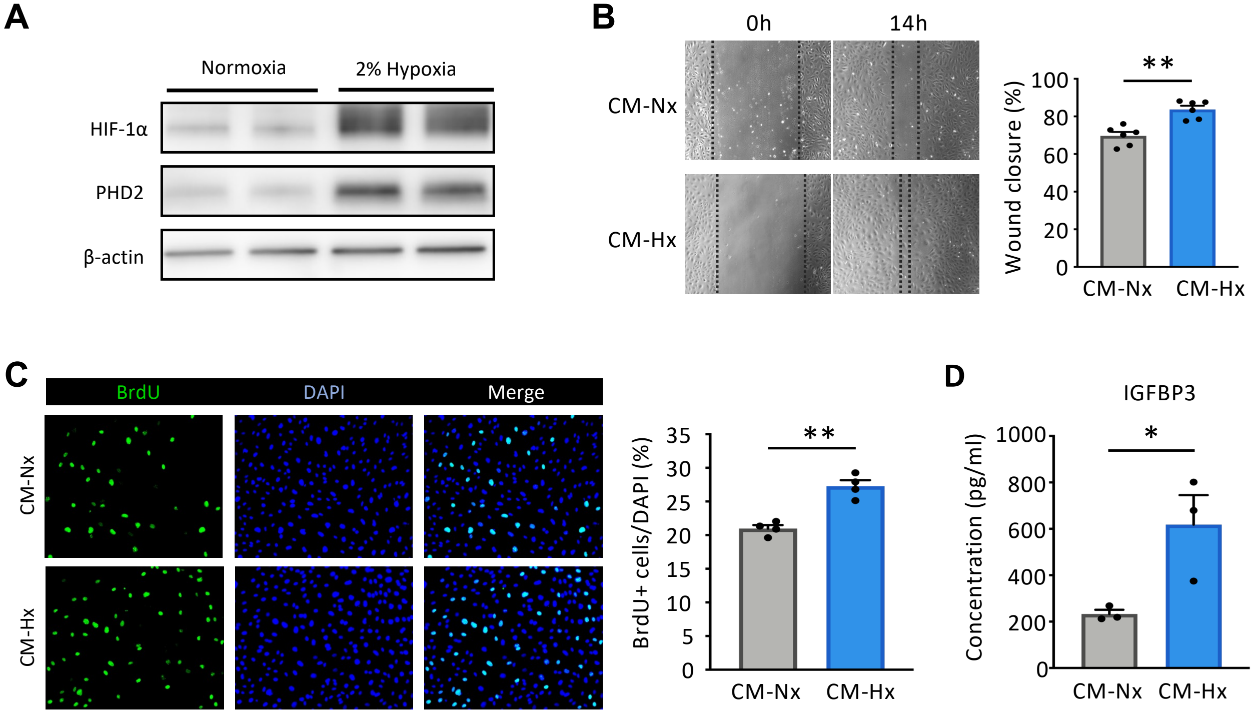
